# A chromosome-level genome assembly and annotation of the swan mussel *Anodonta cygnea* (Bivalvia: Unionidae)

**DOI:** 10.64898/2026.12.08.772208

**Authors:** Arianna Lord, Marco R. Giulio, Julie Conrads, Astrid Böhne, Rita Monteiro, Thomas Marcussen, Torsten H. Struck, Rebekah A. Oomen, Claudio Ciofi, Maria Angela Diroma, Chiara Natali, Chiara Vergata, Alexandra A.-T. Weber

## Abstract

Freshwater mussels (order Unionida) are long-lived ecosystem engineers with distinctive reproductive biology, but they are declining worldwide. Their reproductive modes range from separate sexes to hermaphroditism, and many species have doubly uniparental inheritance of mitochondria, a system found only in bivalves that is thought to be linked to sex determination. Here, we present a chromosome-scale genome assembly of the swan mussel, *Anodonta cygnea* (Linnaeus, 1758), a widespread European species recently listed as Vulnerable by the IUCN. We combined PacBio HiFi sequencing with Dovetail Omni-C data and generated a 2.46 Gb assembly with a scaffold N50 of 123.98 Mb and 95.5% of the sequence placed in 19 chromosome-scale scaffolds. The assembly is highly complete (BUSCO metazoa_odb10: 96.0% complete), and 53.5% of it consists of repetitive elements. Using species-specific RNA-seq data and OrthoDB Metazoa proteins as evidence, we annotated 48,573 genes, of which 21,276 were functionally annotated. We also assembled the complete mitogenome (15,612 bp), which closely matches previously published *A. cygnea* mitogenomes. Finally, we identified a potentially novel bacterial co-biont (class Mollicutes) whose 16S rRNA gene shares only 85% identity with its closest match in NCBI. As the first chromosome-scale genome of a native European unionid, this resource will support conservation genomics, such as assessments of genetic diversity and genetic load in declining populations, and research on the evolution of hermaphroditism and sex determination in freshwater mussels.

**Significance:** Freshwater mussels are declining worldwide, yet chromosome-scale genomes exist for only a few species, mostly from East Asia. We present the first chromosome-scale genome assembly and annotation for a native European freshwater mussel, the swan mussel *Anodonta cygnea*, a widespread species recently listed as Vulnerable by the IUCN. Unlike most freshwater mussels, which have separate sexes, *A. cygnea* is predominantly hermaphroditic. This genome provides a resource for conservation genomics, including assessments of genetic diversity and genetic load, for research on the evolution of reproductive modes and sex determination, and for comparative genomics across molluscs.

## Introduction

Freshwater mussels (order Unionida) are long-lived filter feeders that contribute to nutrient cycling, water clarity, and benthic habitat structure (Vaughn 2018), yet nearly half of Unionida species assessed by the IUCN are threatened or near threatened (Böhm et al. 2021). As of 2026, 16 Unionida genomes have been released, most of them at contig level (Gomes-dos-Santos et al. 2023a; Gomes-dos-Santos et al. 2023b; Gomes-dos-Santos et al. 2023c; Faust et al. 2025), and the few chromosome-scale assemblies available are from East Asian species (e.g. Ma et al. (2024); Chen et al. (2025a)). This likely reflects, in part, the difficulty of extracting high-quality, high-molecular-weight DNA from molluscs, a process often hampered by co-extracted metabolites such as polysaccharides and polyphenolic compounds (Adema 2021; Giulio et al. 2026). Many mollusc genomes are also large, repeat-rich, and highly heterozygous (Chen et al. 2025b), all of which can make genome assembly challenging.

The swan mussel *Anodonta cygnea* (Linnaeus, 1758) is one of the largest European freshwater mussels (Lopes-Lima et al. 2024). It is widely distributed across Europe and western Asia, yet it has been recently evaluated as ‘Vulnerable’ by the IUCN Red List of Threatened Species (Lopes-Lima et al. 2024). It mainly inhabits lakes, ponds, and slow-flowing waters with soft, fine sediments. While most unionids are gonochoric and show doubly uniparental inheritance (DUI) of mitochondria, *A. cygnea* is one of the few European species that is predominantly hermaphroditic (Lima et al. 2012). It carries a “hermaphrodite-type” mitochondrial genome (Breton et al. 2011; Chase et al. 2018) and has been reported to self-fertilise under laboratory conditions (Bloomer 1940, 1943). The genetic basis of this reproductive mode, and its consequences for the evolution of sex-related traits, remain open questions in unionid biology.

Investigating questions such as these will benefit from a chromosome-scale and annotated reference genome. A high-quality PacBio HiFi draft assembly of *A. cygnea* was previously published (Faust et al. 2025), consisting of 2,008 contigs with a N50 of 2.7 Mb, and no accompanying gene annotation. Here, we used Omni-C chromatin conformation capture data to scaffold HiFi contigs to chromosome level, and transcriptome data generated within the Biodiversity Genomics Europe (BGE) project to produce a gene annotation. The generation of this reference resource was coordinated by the European Reference Genome Atlas (ERGA) initiative’s Biodiversity Genomics Europe (BGE) project, supporting ERGA’s aims of promoting transnational cooperation to promote advances in the applications of genomics technologies to protect and restore biodiversity (Mazzoni et al. 2023). To our knowledge, this is the first chromosome-scale reference genome of a native European unionid. It provides a resource for population and conservation genomics, for research on the evolution of reproductive modes and sex determination, and for comparative genomics across Mollusca.

## Materials and Methods

### Sampling

PacBio and RNA-seq data were generated from a single individual collected from Türlersee, Switzerland (Figure 1). Tissue has been deposited at the Natural History Museum Bern, Switzerland (voucher ID: NMBE584870). Omni-C data were generated from an additional individual collected in Lake Lucerne, Switzerland (47.010784°N, 8.315248° E) on 14 August 2025. Molecular species identification, DNA extraction and PacBio library preparation and sequencing are described in Faust et al. (2025).

**Figure 1.**
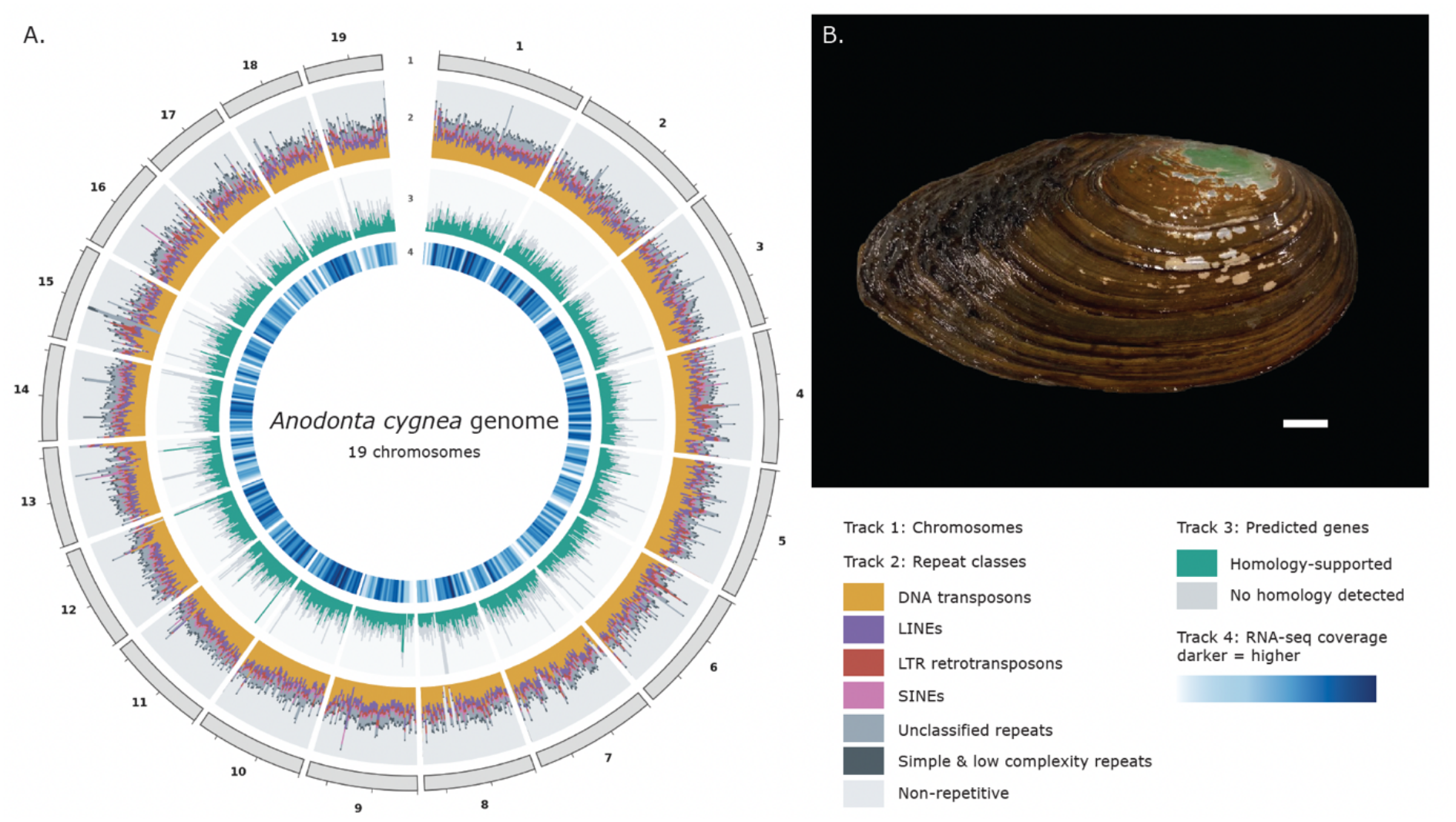
Genome assembly of the swan mussel *Anodonta cygnea*. **(A)** Overview of the 19 chromosome-scale scaffolds (2.34 Gb). Plotted tracks from outside to inside: (1) Chromosomes, with ticks every 50 Mb; (2) Repeat composition in 2 Mb windows, with each window scaled to 100% and divided into repeat classes; (3) Gene density in 2 Mb windows, showing homology-supported genes (from Pfam, eggNOG, BUSCO or OMArk) in green and predicted genes with no supported homology in grey, with full track height corresponding to 100 genes (98.5th percentile), the 18 windows exceeding this are truncated; (4) RNA-seq read density from uniquely mapped reads, shown as log2(CPM per Mb + 1) smoothed windows along each chromosome, darker blue indicates higher transcription. **(B)** The sequenced specimen ID NMBE584870 deposited at the Natural History Museum Bern, Switzerland. scale bar: 1 cm.

### Omni-C library preparation and sequencing

Gill tissue of the Lake Lucerne individual was flash frozen in liquid nitrogen then kept at −80° until used. The Omni-C library was prepared using the Cantata Bio, Dovetail Omni-C kit according to User Guide Version 3.0, Paragraph B, Mammalian and Non-mammalian Animal tissue. The library was sequenced (2 × 150 bp) on a shared NovaSeq X Plus 10B lane at the Functional Genomics Center Zürich (FGCZ), yielding 525.6 million read pairs (~66x coverage).

### RNA extraction and transcriptome sequencing

Snap-frozen mantle tissue from the Türlersee individual was mechanically grinded into a fine powder in liquid nitrogen. Total RNA was then extracted using the Quick-RNA MicroPrep Kit (Zymo Research) following the manufacturer’s instructions. Extracted RNA was quantified in a Qubit Flex Fluorometer (RNA BR assay). An Agilent Bioanalyzer 2100 was used to assess integrity of RNA. We did not observe the typical eukaryotic RNA profile, characterized by two distinct ribosomal RNA peaks. Instead, a single prominent peak corresponding to the 18S rRNA was detected, as previously observed in Diz et al. (2018). We used 700 ng of RNA for library preparation using the Illumina Stranded mRNA library prep kit, following manufacturer’s instructions. Briefly, total RNA was incubated to capture mRNA using poly-T probes. mRNA was then purified, enzymatically fragmented and converted into cDNA. The library was then indexed using a unique dual index combination and sequenced paired-end on a NovaSeq 6000 using a NovaSeq 6000 S1 Reagent Kit v1.5 (300 cycles) for a final yield of 92.3 million read pairs.

### Genome Assembly, scaffolding and quality assessment

Genome size and heterozygosity were estimated with GenomeScope v2.0 (Ranallo-Benavidez et al. 2020) from a 21-mer database of HiFi reads (QV ≥ 20) built with meryl v1.3 (Rhie et al. 2020). We used the HiFi draft assembly of Faust et al. (2025) generated with hifiasm v0.19.9 (Cheng et al. 2021) with purging level −l 1. Omni-C reads were mapped to these contigs with bwa v0.7.17 (Li 2013). For chimeric (split-aligned) reads, only the 5’-most alignment was kept, and pairs with MAPQ < 10 were removed. PCR duplicates were removed with Picard MarkDuplicates v3.3.0 (https://github.com/broadinstitute/picard) and BAM files were indexed with SAMtools v1.22.1 (Li et al. 2009). Contigs were scaffolded with YaHS v1.2.2 (Zhou et al. 2023). Contact maps were generated with Juicer Tools v2.20.00 (Durand et al. 2016) and inspected in Juicebox v2.15 (Durand et al. 2016) for scaffolding errors. The assembly was screened twice for adaptors and contaminants with FCS-adaptor and FCS-GX v0.5.5 (Astashyn et al. 2024). Contiguity was assessed with QUAST v5.3.0 (Gurevich et al. 2013). Consensus quality (QV) and k-mer completeness were estimated with Merqury v1.4.1 (Rhie et al. 2020) using the HiFi k-mer database. Gene content completeness was assessed with BUSCO v6.1.0 (Simão et al. 2015) against the mollusca_ and metazoa_ odb10 and odb12 datasets.

### Co-biont screening and identification

HiFi reads mapping to the bacterial contigs identified by FCS-GX were reassembled with Flye v2.9.4 using the --meta flag (Kolmogorov et al. 2020). The completeness of each resulting contig was assessed with CheckM2 v1.1.0 (Chklovski et al. 2023). Putatively complete bacterial genomes were annotated with the Bakta web server v1.12.2 (Beyvers et al. 2025), and the nucleotide sequence for the 16S rRNA gene was queried against the NCBI nucleotide (nt) database using BLASTn to identify best matching species.

### Mitochondrial genome assembly

The mitochondrial genome was assembled and annotated with MitoHiFi v2 (Uliano-Silva et al. 2023), using *A. cygnea* mitochondrial genome NC_036488.1 as the reference sequence (Soroka and Burzyński 2017). Additional open reading frames between *nad2* and *trnE* were identified with NCBI ORFfinder (using translation table 5; ATG and alternative start codons; minimum length 30 nt) and queried against NCBI RefSeq protein with BLASTp.

### Repeat annotation and TE landscape

Repeats were identified *de novo* in the final assembly with RepeatModeler v2.0.9 (Flynn et al. 2020) with LTR structural discovery enabled (-LTRStruct). The assembly was soft-masked with RepeatMasker v4.2.6 (Smit et al. 2015) using the resulting species-specific repeat library generated by RepeatModeler. A repeat landscape was generated with calcDivergenceFromAlign.pl and createRepeatLandscape.pl. These steps were carried out using the Dfam TE Tools container v2.01.

### Gene annotation and assessment

RNA-seq reads were mapped to the soft-masked assembly with HISAT2 v2.2.2 (Kim et al. 2019). Protein-coding genes were predicted using the braker3:v3.1.3 container (Gabriel et al. 2024), using RNA-seq alignments and OrthoDB Metazoa proteins as evidence. BRAKER3 produces three gene sets: GeneMark-ETP (using extrinsic evidence), AUGUSTUS (trained on a filtered GeneMark subset), and a combined set merged with TSEBRA (Gabriel et al. 2021). Proteome completeness was assessed with BUSCO v6.1.0 in protein mode against the mollusca_odb12, and metazoa_odb12 datasets. For the GeneMark-ETP set, we retained the longest isoform per gene, then computed gene-structure statistics with AGAT v1.4.2 (https://github.com/NBISweden/AGAT) and assessed the proteome with OMArk v0.5.0 (Nevers et al. 2025) against the OMAmer LUCA.h5 database. Functional annotation was done using eggNOG-mapper v2.1.14 (Cantalapiedra et al. 2021) against the eggNOG v5.0.2 database (Huerta-Cepas et al. 2019) and HMMER v3.4 (https://hmmer.org/) hmmsearch against Pfam-A v39.0 database (Paysan-Lafosse et al. 2025), using family-specific gathering thresholds (--cut_ga) as significance cutoffs. A gene was considered homology-supported if it had a BUSCO (mollusca_odb12) match, a lineage-consistent OMArk placement, an eggNOG ortholog, or at least one Pfam domain. Genes were flagged as TE-derived if their protein had a hit to a TE-associated Pfam family, selected by keyword search of family descriptions (Table S1). tRNA genes were predicted with tRNAscan-SE v2.0.13 (Chan et al. 2021) and filtered with EukHighConfidenceFilter to exclude likely pseudogenes.

## Results

### Genome assembly, scaffolding, and quality assessment

Two PacBio libraries from the same *A. cygnea* individual were constructed and sequenced on two SMRT cells, yielding a total of ~50.4 Gb of HiFi data, providing ~20x coverage. The HiFi reads had a mean length of 15,593 bp and 15,916 bp for the two libraries. The initial hifiasm draft assembly was 2.45 Gb in size, consisted of 2,008 contigs with a N50 of 2.7 Mb and had a BUSCO completeness of 96% (Single copy: 94.3%, D:1.7%) when assessed against the metazoa_odb10 lineage (Faust et al. 2025). Scaffolding with Omni-C data and YaHS resulted in 540 scaffolds, 19 of which were chromosome scale (Table 1, Figure S1). In total, 95.5% of the draft assembly was assigned to these 19 chromosomes. The final scaffolded assembly had a N50 of 124 Mb, k-mer completeness of 98.6%, and BUSCO completeness of 96% (Single copy: 94.7%, D:1.3%) when assessed against the metazoa_odb10 lineage. Assessment of BUSCO completeness against other lineages (metazoa_odb12, mollusca_odb10, and mollusca_odb12) is reported in Table 1.

**Table 1.** *Anodonta cygnea* genome assembly and annotation statistics.

|  | ***Anodonta cygnea* assembly** |
|---|---|
| Total length | 2,455,113,612 bp |
| Quantitative assembly metrics | 6:C:56 |
| Chromosome-scale scaffolds | 19 |
| Total number of scaffolds | 540 |
| % assembly assigned to chromosomes | 95.5% |
| Contig N50 (draft assembly) | 2.7 Mb |
| Scaffold N50 (scaffolded assembly) | 124.0 Mb (123,975,415 bp) |
| % k-mer completeness | 98.6% |
| Genome-wide heterozygosity | 0.34% |
| Assembly BUSCO (metazoa_odb10 n=954) | C:96%[S:94.7%,D:1.3%],F:2.8%,M:1.2% |
| Assembly BUSCO (mollusca_odb10 n=5295) | C:84.2%[S:83.0%,D:1.3%],F:5.5%,M:10.2% |
| Assembly BUSCO (metazoa_odb12 n=672) | C:89.6%[S:89.0%,D:0.6%],F:8.9%,M:1.5% |
| Assembly BUSCO (mollusca_odb12 n=4421) | C:90.0%[S:89.2%,D:0.8%],F:8.3%,M:1.7% |
| % RNA-seq reads mapped | 94.86% |
| % Repeat content | 53.50% |
| Number of predicted genes<br>(GeneMark-ETP) | 48,573 |
| GeneMark-ETP predicted proteins BUSCO (metazoa_odb12 n=672) | C:95.4%[S:94.5%,D:0.9%],F:4.5%,M:0.1% |
| GeneMark-ETP predicted proteins BUSCO (mollusca_odb12 n=4421) | C:92.4%[S:90.7%,D:1.7%],F:5.7%,M:1.9% |

### Co-biont identification

Screening the assembly identified 24 contigs with bacterial hits, all of which FCS-GX assigned to species within the class Mollicutes. Reassembling the HiFi reads that mapped to these contigs with Flye (--meta) did not produce any circularized genomes. The three longest contigs were contig_4 (539,332 bp), contig_2 (103,570 bp), and contig_1 (100,151 bp), with coverages of 1064x, 477x, and 541x, respectively (Table S2). CheckM2 revealed that all three contigs use translation table 4 (in which UGA codes for tryptophan instead of stop). Each contigs scored 0% for contamination and contig_4 was scored as 85.83% complete, contig_2 as 13.75% complete and contig_1 as 14.16% complete. Annotation of contig_4 using Bakta (Beyvers et al. 2025) identified 519 coding sequences (CDSs), 26 tRNAs, 2 rRNAs, 1 tmRNA, 1 ncRNA, and 1 CRISPR array (Table S3). The 16S sequence from contig_4 did not have any close matches in the NCBI nucleotide (nt) database as indicated by the top 50 hits having percent identity values in the range of 84.8% to 85.8% (Table S4). The top hits were either *Mycoplasma* species or unnamed bacteria associated with the small abalone *Haliotis diversicolor*, the hydrothermal vent gastropod *Cyathermia naticoides*, or the brittle star *Gorgonocephalus chilensis*.

### Mitochondrial genome

We assembled a circular mitochondrial genome consisting of 15,612 bp and containing 37 genes composed of 13 protein-coding genes, 22 tRNAs, and 2 rRNAs (Table S5). This closely matched the length of the reference sequence (NC_036488.1: 15,613 bp). We checked the mitochondrial sequence between *nad2* and *trnE* genes for a putative *h-orf* (hermaphroditic open reading frame). The nucleotide sequence between *nad2* and *trnE* genes was 268 bp (positions 10,505–10,772), and sequence identity in this region is identical to other *A. cygnea* mitogenomes on NCBI (accession numbers MN594532, MF781083, NC_036488). NCBI ORFfinder identified nine short open reading frames in this region ranging from 15 to 37 amino acids in length (Table S6). None of these had any significant hits in the RefSeq protein database.

### Repeat Annotation and TE landscape

Over half (53.5%) of the assembly consisted of repetitive elements, of which interspersed repeats accounted for 50.6% (Figure 1A, Table S7). DNA transposons were the most abundant class (23.9%), followed by retroelements (16.4%), of which LINEs (8.9%), Long Terminal Repeat (LTR) elements (4.2%) and SINEs (3.3%) were the main contributing classes. A further 10.4% were unclassified repeats. In the repeat landscape there was a pronounced peak at low Kimura divergence levels (~2–4%) (Figure S2). LTR Gypsy elements were concentrated at the lowest divergence levels (<2%), suggesting very recent activity, whereas DNA transposons contributed the most at intermediate levels of divergence (2–15%).

### Gene Annotation and assessment

The final BRAKER TSEBRA output consisted of 11,340 genes (11,933 transcripts), the GeneMark-ETP set consisted of 48,573 genes (49,333 transcripts), and the AUGUSTUS set consisted of 59,624 genes (60,087 transcripts). Against the metazoa_odb12 lineage, BUSCO completeness was highest for the GeneMark-ETP set (C:95.4%[S:94.5%,D:0.9%], F:4.5%,M:0.1%,n:672), followed by the AUGUSTUS set (C:83.9%[S:82.1%,D:1.8%], F:13.5%,M:2.5%,n:672), while the TSEBRA output had the most missing genes (C:80.7%[S:78.7%,D:1.9%],F:2.8%,M:16.5%,n:672). Since it was most complete, we used the longest isoforms per gene in the GeneMark-ETP set to characterize gene structure, homology support, and for functional annotation (Table S8). Mean gene length was 19,901 bp (median 5,290 bp), with a mean of 5.4 exons per gene. Mean exon length was 257 bp (median 141 bp) and mean intron length was 4,167 bp (median 2,149 bp). In total 14,248 genes were single-exon. OMArk assessed completeness against 8,517 conserved hierarchical orthologous groups (HOGs) of Autobranchia, of these 81.55% were present in single copy, 11.17% were duplicated, and 7.28% were missing. Of all proteins in the proteome, 19,889 were placed in gene families consistent with the lineage and no proteins were classified as contaminants. Functional annotation with eggNOG-mapper assigned orthologs to 21,276 proteins, of which 14,366 were assigned a gene name, 13,807 had GO terms, and 13,387 had KEGG assignments (Table S9). Pfam domains were identified in 22,823 proteins, spanning 8,493 distinct families. Nearly all of the predicted genes are located on the 19 chromosome-scale scaffolds (99.2%; 48,183 genes). Of these, 56% (27,025) of the proteins have homology support from at least one of BUSCO, OMArk, eggNOG-mapper, or Pfam (Figure 1A). Of the 24 TE-associated Pfam families detected among the predicted proteins (Table S10), the most frequent were the hAT transposase dimerisation domain, reverse transcriptase, the integrase core domain, DDE transposase, and Mutator-family transposase. In total 659 genes were flagged as TE-derived. In addition to protein-coding gene annotation, a total of 40,902 tRNA genes were predicted, of which 34,766 were classified as possible pseudogenes. After filtering with EukHighConfidenceFilter, 877 high-confidence tRNAs were retained, decoding all 20 standard amino acids and a single selenocysteine tRNA.

## Discussion

The 19 chromosomes in our assembly are congruent with the 2n = 38 karyotype typical of unionid mussels (Jenkinson 2014). Our assembly represents the second high-quality genome for the tribe Anodontini, with broad similarities to the genomic composition of *Sinanodonta woodiana* with 53.96% repetitive content and 44,785 predicted genes (Chen et al. 2025a). It is also broadly consistent with other available Unionidae genomes (*Nodularia douglasiae*: 48.21% repeats, 36,556 predicted genes (Park et al. 2026); *Unio delphinus*: 52.93% repeats, 44,382 predicted genes (Gomes-dos-Santos et al. 2023c); *Unio pictorum* 49.98% repeats, 46,138 predicted genes (Gomes-dos-Santos et al. 2023a)).

Alongside the nuclear genome of *A. cygnea*, we also assembled the genome of a bacterial co-biont that likely belongs to the class Mollicutes, a group of bacteria lacking cell walls. Mollicutes have been identified as co-bionts of a range of organisms, including both marine and freshwater molluscs (Minton 2025). The closest match in the NCBI database for 16S gene of the co-biont was an uncultured bacterium isolated from a marine gastropod (*Haliotis diversicolor*). This low identity (85%) suggests that the co-biont identified here may represent a new, uncharacterized Mollicute lineage at the genus or family level.

Many gonochoric unionids have DUI with separate female- and male-transmitted mitogenomes, each carrying a lineage-specific ORF (*f-orf* and *m-orf*) (Breton et al. 2011). Hermaphroditic unionid species revert to uniparental inheritance and typically carry a single female-derived H-type mitogenome which contains an *h-orf*, thought to derive from the *f-orf*, located between the nad2 and trnE genes (Breton et al. 2011; Guerra et al. 2017). Previous studies have searched for an *h-orf* in *A. cygnea* with conflicting results. Soroka and Burzyński (2017) found no ORFs of appreciable length in this region, while Chase et al. (2018) proposed a short (34 amino acids) putative *h-orf*. Our results do not fully match either previous report, likely because of differences in ORF-detection criteria. These discrepancies cannot be attributed to sequence variation, because the *nad2*–*trnE* intergenic sequence is identical in mitogenomes from Poland (Soroka and Burzyński 2017), Germany (Chase et al. 2018), Portugal (Riccardi et al. 2020), and Switzerland (this paper). While the *h-orfs* of other species of hermaphroditic unionids are lengthened and carry repeat motifs (Breton et al. 2011; Chase et al. 2018), this region in *A. cygnea* is shortened and lacks these characteristic features. Together these observations suggest that the *h-orf* may be highly degenerated in *A. cygnea*. To conclude, we have generated and characterized a high-quality genomic resource for *A. cygnea*, a widespread but declining freshwater mussel. This genome will support future work on the evolution of reproductive modes, population genomics, and comparative genomics across molluscs.

## Acknowledgements

We thank Pascal Stucki (Aquabug) for support in the field. We are grateful to Niklaus Zemp for bioinformatic support. Data produced and analysed in this paper were generated in collaboration with the Genetic Diversity Centre (GDC), ETH Zurich. PacBio HiFi data and transcriptomic data were generated by the Biodiversity Genomics Europe (BGE) Project (Grant no. 101059492), funded by Horizon Europe under the Biodiversity, Circular Economy and Environment call (REA.B.3); co-funded by the Swiss State Secretariat for Education, Research and Innovation (SERI) under contract numbers 22.00173 and 24.00054; and by the UK Research and Innovation (UKRI) under the Department for Business, Energy and Industrial Strategy’s Horizon Europe Guarantee Scheme. AL was supported by the SNSF MAPS grant #230666 to AATW, which also funded Omni-C data generation.

## Author contributions

**AL:** investigation, formal analysis, software, data curation, visualization, writing – original draft, writing – review & editing. **MRG:** investigation, writing – review & editing. **JC:** investigation, writing – review & editing. **AB, THS, RAO:** resources, data curation, project administration, funding acquisition, writing – review & editing. **RM, TM:** resources, data curation, project administration, writing – review & editing. **CC:** investigation, funding acquisition, writing – review & editing. **CN, CV:** methodology, writing – review & editing. **MAD:** data curation, writing – review & editing. **AATW:** conceptualization, methodology, investigation, resources, supervision, project administration, funding acquisition, writing – original draft, writing – review & editing.

## Data and code availability

PacBio HiFi sequencing data and transcriptome sequencing data are available on ENA under the Bioproject number PRJEB77385.

## Notes

https://www.ebi.ac.uk/ena/browser/view/PRJEB77385

### Competing Interest Statement

The authors have declared no competing interest.

