## Supplementary Figures for "A chromosome-level genome assembly and annotation of the swan mussel *Anodonta cygnea* (Bivalvia: Unionidae)"

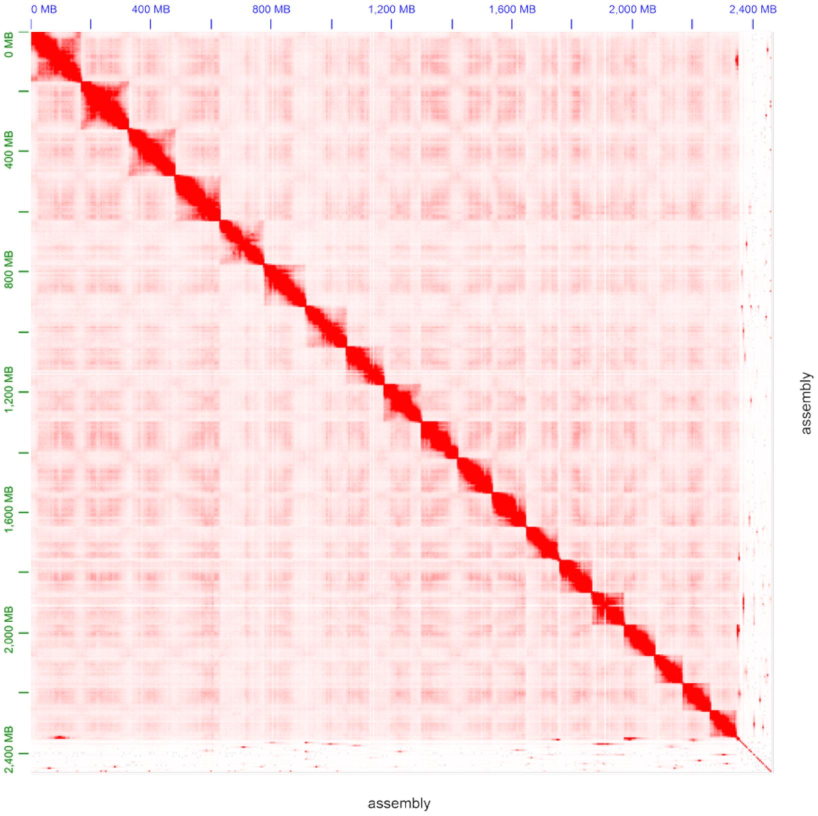



**Figure S1.** Contact map of scaffolded assembly. Strong signal along diagonal shows 19 chromosome scale scaffolds ordered from largest to smallest. Unplaced scaffolds are grouped at the bottom right.

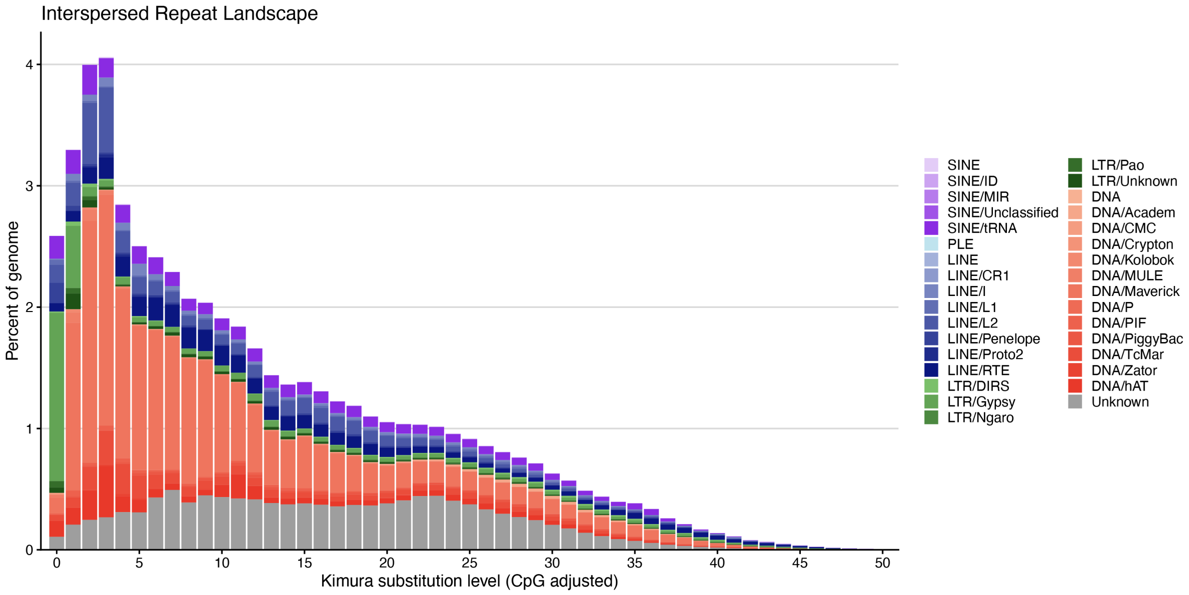



**Figure S2.** Interspersed repeat landscape. Contributing proportions of transposable element classes (shown by colour) by Kimura divergence from their consensus sequences (CpG-adjusted). Lower divergence suggests more recent insertion activity. LTR/Gypsy peaks at 0–1% divergence, while DNA/Maverick is the largest single class at most substitution levels.
